# Graph-Level Embedding of Tumor-Specific Networks Groups Mutationally Diverse Tumors

**DOI:** 10.64898/2026.12.02.770757

**Authors:** İdil İlayda Duran, Latif Hatipoglu, Nurcan Tuncbag

## Abstract

Tumors with heterogeneous mutation profiles can perturb similar pathways, presenting a challenge for patient stratification. Existing network-based approaches typically represent tumors as feature vectors over a shared reference network, while direct comparisons of tumor-specific networks are constrained by limited overlap in their constituent proteins and interactions. Here, we introduce a framework that compares tumor-specific networks through graph-level embeddings. Tumor-specific networks are reconstructed using random walk with restart and a degree-preserving null-model to account for the influence of interactome topology on network propagation scores. Graph-level representations are learned using InfoGraph, and clustering solutions are selected through multi-objective Pareto optimization. We applied our framework to 373 glioblastoma tumors from TCGA, selected because of their extensive intertumoral heterogeneity. The learned embeddings preserved tumor identity, successfully retrieving the original network for every structurally perturbed network in a held-out test set. Despite the absence of clinical information during modelling, the identified tumor subgroups exhibited differences in overall survival, with one subgroup displaying substantially longer median survival (26 months versus 8-12 months). Network proximity analysis further revealed subgroup-specific therapeutic candidates and potential drug combinations. By shifting the unit of comparison to graph-level representations of tumor-specific networks, our framework offers a new approach to resolving intertumoral heterogeneity.

## Introduction

Complex diseases, including cancer, often arise from perturbations of interconnected molecular processes, in which the effects of individual gene alterations depend on their network context (1). This view has motivated a broad class of network models in which molecular measurements are mapped onto biological interaction networks and analysed through the structure of the underlying graph (2–7). Network propagation is a central computational approach in this setting (8–11). Diffusion-type processes on a graph spread sparse, gene- or protein-level signals to their network neighbourhoods, so that tumors with different altered proteins in the same functional module become comparable (10–12). Random walk with restart (RWR) is a widely used instance of such a process (7, 8, 10, 11, 13–15). It can be formulated as a discrete-time Markov chain on the interactome whose stationary distribution, governed by a restart probability, balances local network structure against fidelity to the initial signal (12, 16, 17). Propagation-derived profiles have been used for subtyping, prognosis, and therapy response prediction across cancers (7, 10, 11, 14, 15, 18, 19), as well as in non-malignant conditions (13, 20).

A prominent example is network-based stratification (NBS), which clusters tumors based on their propagated mutation profiles (10). Its supervised extension, NBS², further optimizes interaction weights to preserve subtype-specific pathway signals and improve the classification of tumors into predefined subtypes (11). Later extensions have broadened the input to combined mutation and expression data (19), replaced the matrix factorization step with deep autoencoders (15), and propagated mutations over metabolic networks before deep clustering (14, 18). RCoxNet couples RWR-smoothed mutation profiles with a deep Cox survival model (7). Although these approaches incorporate network topology into patient stratification, each patient is ultimately represented as a vector over a single interactome. None explicitly reconstruct individual tumor-specific networks. Additionally, propagation scores are shaped by the degree structure of the reference interactome, and highly connected proteins accumulate probability largely independently of which genes are mutated. Without correction, networks extracted from propagation profiles may therefore reflect reference topology rather than tumor-specific alterations (8). Degree-preserving rewiring provides a topology-matched null model for this effect. Nodes whose propagation scores can be reproduced from connectivity alone can then be filtered out, allowing tumor-specific signals to be retrieved more reliably (8).

Beyond these stratification methods, network approaches to somatic mutations have often operated at the cohort level, identifying subnetworks recurrently altered across tumors (4, 5). Tumor-specific networks have also been reconstructed by integrating somatic mutations with the interactome (21), transcriptomic data with gene regulatory or signaling networks (3, 22), modeling extracellular matrix (ECM)-induced signaling to characterize multi-omics-derived patient groups (2), or combining network propagation with graphlet-based analysis (9). In these studies, tumors are ultimately compared through derived features, such as affected pathways. Comparing tumors through their networks requires representations of entire graphs. Network representation learning facilitates downstream analyses by transforming complex biological networks into low-dimensional embeddings (23). Previous approaches, such as Network Embedding-based Stratification (NES), have used node-level embeddings from a shared interactome to construct patient representations from somatic mutation profiles (6). Graph neural networks have also been widely applied to cancer subtyping (24–26) but in most of these studies, each patient is a single node in a patient similarity graph. Neither formulation represents each tumor as a graph in its own right. Graph-level representation learning methods, such as InfoGraph (27), learn representations of entire networks by maximizing mutual information between graph-level and local substructure representations, providing an unsupervised framework for comparing tumor-specific network topologies.

Patients selected by the same clinical criteria can still differ in treatment response and survival, partly because such cohorts contain subgroups whose members share clinical or molecular features (28). Partitioning low-dimensional representations of tumors to identify these subgroups is therefore a key step toward personalized treatment. Stratification results, however, depend on the data and methods used, and there is no agreed number of subtypes for many cancers (29). GBM subtypes, for instance, have been substantially redefined since 2006 (30). This lack of consensus poses a challenge for unsupervised methods that require the number of subtypes to be specified in advance (29). Existing network-based methods address this in different ways: NBS uses consensus clustering to obtain robust stratifications (10), whereas NES sets the number of subtypes to that reported in the literature (6). Each of these approaches relies on a single criterion, whereas a meaningful stratification should balance multiple complementary properties, such as robustness, network-level coherence of the resulting groups, and a balanced distribution of patients across them. In this study, we developed a computational framework that stratifies tumors by learned graph-level embeddings of tumor-specific networks, rather than by the genes or interactions these networks share. Tumor-specific networks are reconstructed from somatic mutations by RWR on a reference interactome, using a degree-preserving null model to remove nodes whose propagation scores reflect interactome topology rather than tumor-specific alterations. Each network is then embedded as a whole graph, and clustering solutions are selected without using survival information. We applied the framework to 373 glioblastoma (GBM) tumors from TCGA, a cancer characterized by extensive intertumoral and intratumoral heterogeneity (31), and evaluated the resulting subgroups on data not used for their selection: survival, somatic mutations, copy-number alterations, established GBM molecular subtypes, and pathway-level characteristics. The subgroups differed in survival and molecular features, and network proximity analysis of their core networks suggested subgroup-specific drug combinations. Together, these results show that graph-level representations of tumor-specific networks capture clinically and biologically relevant heterogeneity in GBM.

## Results

### An integrative network-based framework for tumor representation learning and stratification

We developed a computational framework for tumor stratification based on graph-level embeddings of tumor-specific networks, which compares tumors by the structure of their networks rather than by shared network components (**Fig. 1**). The framework consists of three stages: (i) reconstruction of tumor-specific networks by network propagation with degree-preserving permutation filtering (**Fig. 1a**), (ii) graph-level representation learning with InfoGraph (**Fig. 1b**), and (iii) multi-objective selection of tumor clusters (**Fig. 1c**). In the first stage, each tumor’s mutated proteins were used as seed nodes for RWR on the reference interactome. To distinguish mutation-associated signals from those driven by interactome topology, we generated 1,000 degree-preserving rewired versions of the interactome and repeated RWR with the same seeds on each. Degree-preserving rewiring disrupts the original interaction patterns while preserving the degree of each node. Nodes that consistently retain high RWR scores across rewired networks may therefore reflect topological accessibility rather than mutation-associated signals. For each tumor and node, we counted the number of rewired networks in which the node’s RWR score was strictly lower than its score in the original interactome. Nodes with counts ≥ 990 were filtered. An induced subgraph was constructed from the selected nodes, and its largest connected component was identified. The tumor’s original mutation seed nodes were then reintroduced, and the final tumor-specific network was constructed as the induced subgraph of the original interactome containing these nodes. By applying this stringent cutoff, we aimed to reduce the contribution of nodes whose high RWR scores could be explained by their topological accessibility in the degree-preserving null model. The seed nodes were then reintroduced, and the largest connected component of the induced subnetwork was taken as the final tumor-specific networks (**Fig. 1a**).

**Figure 1.**
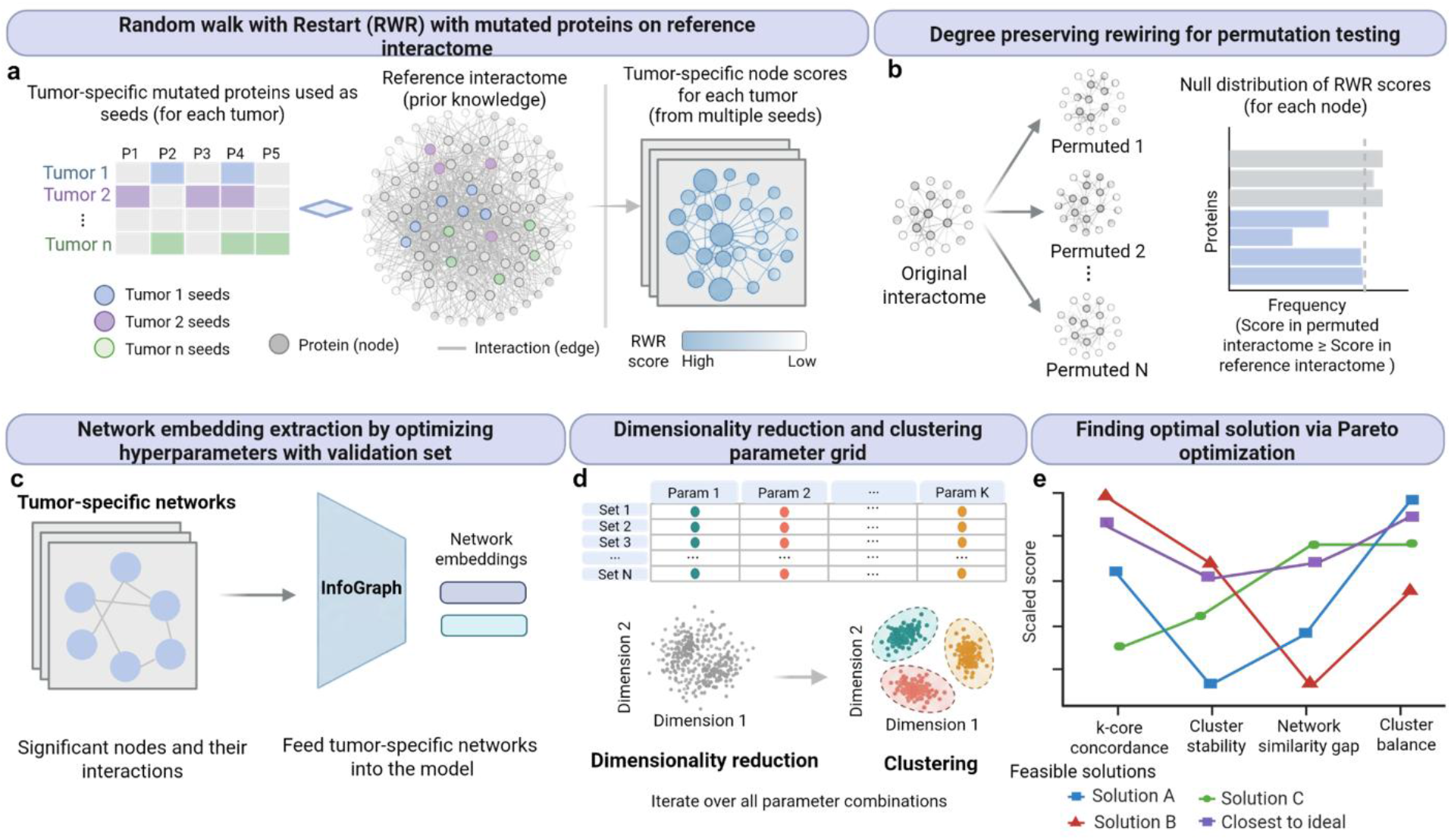
Framework for tumor stratification based on graph-level embeddings of tumor-specific networks. (a) Mutated proteins of each tumor are used as seeds for RWR on the HIPPIE interactome. (b) RWR is repeated on 1,000 degree-preserving rewired interactomes; proteins whose scores are reproduced by the rewired networks are removed, yielding tumor-specific networks. (c) InfoGraph embeds each network as a whole graph; hyperparameters are selected by how well edge-perturbed copies retrieve their original network. (d) Dimensionality reduction and clustering methods are evaluated across parameter grids. (e) Pareto optimization over four survival-independent objectives identifies non-dominated solutions, and the solution closest to the ideal point is selected. (a-e) Figure was created by BioRender (32).

In the second stage, we embedded the tumor-specific networks with InfoGraph, an unsupervised graph representation learning method. Because no ground truth exists for such embeddings, we assessed whether the model preserves tumor identity under structural perturbation. We used the original tumor networks for training (**Fig. 1b**). Besides, we generated 100 perturbed tumor networks by randomly removing 10% of the edges in the original tumor networks. We divided them into validation (30 networks per tumor) and test (70 networks per tumor) sets. Hyperparameters were tuned in two steps: first, hidden dimensions, number of layers, and learning rates, and then embedding dimensionality, batch size, and prior regularization settings. Configurations were ranked by how well perturbed networks retrieved their original tumor network among all original networks, using top-1 retrieval accuracy and mean reciprocal rank (MRR), with the cosine similarity gap between the embeddings of perturbed networks and their corresponding original tumor networks. The selected configuration was then evaluated on the held-out test set.

In the final stage, the learned graph embeddings were used for tumor stratification through a systematic evaluation of dimensionality reduction and clustering algorithms. We explored combinations of two dimensionality reduction methods (t-SNE, and UMAP) and three clustering algorithms (affinity propagation, HDBSCAN), together with their respective hyperparameter configurations (**Fig. 1c-d**). Each clustering solution was evaluated using two network-based metrics: k-core concordance and network similarity gap, and two clustering solution-based metrics: cluster stability and cluster size balance. These metrics were integrated through a multi-objective Pareto optimization to identify non-dominated solutions representing different trade-offs between clustering robustness, network representability, and tumor distribution across clusters (**Fig. 1e**). Together, this framework enables the reconstruction of tumor-specific molecular networks, their transformation into informative graph-level representations, and the identification of robust and prognostically informative GBM tumor subgroups.

### Degree-preserving permutation recovers tumor-specific propagation signals

Permutation-filtering removes nodes whose high RWR probabilities can be reproduced in degree-preserving rewired interactomes. Because RWR assigns a score to every node in the interactome, an RWR-only network requires a cutoff. To compare the two approaches at equal network size, we built an RWR-only network for each tumor from its top-scoring nodes, with as many nodes as the tumor’s permutation-filtered network. We then counted, for each protein, the number of tumor networks containing it under each approach (**Fig. 2a**). Without filtering, tumor networks were dominated by highly connected proteins. Of the 194 proteins in the top 1% of the HIPPIE degree, 141 (72.7%) appeared in at least half of the tumor-specific networks obtained with RWR-only (**Fig. 2a**). Permutation filtering removed this shared core while retaining tumor-relevant signals. APP and VIRMA, which are not known GBM drivers (33), were present in all RWR-only tumor-specific networks, but in only 44 and 36 permutation-filtered networks, respectively. On the other hand, TP53 and EGFR, which are frequently mutated in GBM, remained among the most recurrent nodes in permutation-filtered networks. They occurred in 131 and 103 permutation-filtered networks, respectively, exceeding the 116 and 87 tumors in which they were mutated and reintroduced as seeds, which indicates that they were also reached through propagation from other mutated proteins (**Fig. 2a**). Because the same hub proteins appeared in most networks, RWR-only networks were highly similar to one another, with median pairwise overlap coefficients of 0.55 for nodes and 0.63 for edges while the median pairwise overlap coefficients for nodes and edges in permutation-filtered RWR networks decreased significantly to 0.03 and 0.005, respectively.

**Figure 2.**
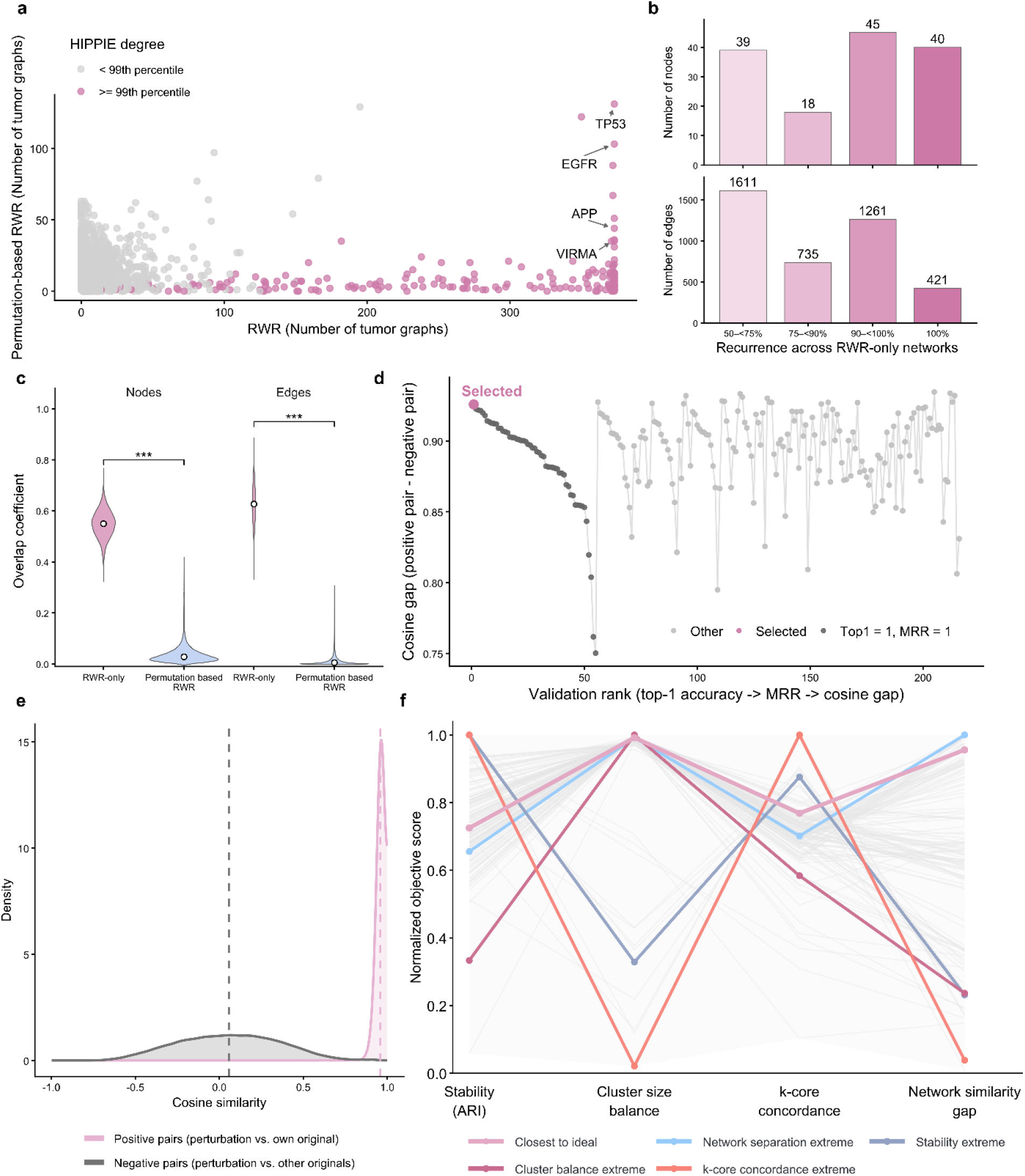
Permutation-based RWR yields distinct tumor-specific networks, and multi-objective selection identifies a stable, balanced clustering solution. (a) Number of tumor networks containing each protein under RWR only (x-axis) and permutation-based RWR (y-axis). For comparability, each RWR-only network was restricted to the node count of the permutation-filtered network of the same tumor. Proteins in the top 1% of HIPPIE degree are shown in pink; labelled hubs are retained because they are frequently mutated and reintroduced as seeds. (b) Node and edge recurrence across RWR-only networks; 40 nodes and 421 edges occurred in all networks. (c) Pairwise overlap coefficients between tumor networks. Medians (white nodes) of pairwise overlap was 0.55 and 0.03 for nodes, and 0.63 and 0.005 for edges, for RWR-only and permutation-filtered networks, respectively. Median edge overlap was 0.63 and 0.005, respectively (paired Wilcoxon signed-rank test over tumor pairs, p-value < 0.001 for both. (d) Test-set cosine similarity gap (70 perturbed networks per tumor, 10% of edges removed) for InfoGraph configurations ordered by validation rank (top-1 accuracy, then MRR, and then cosine gap). The cosine gap distinguished configurations with perfect top-1 accuracy and MRR. The plot reports the values on the validation set, which contains 30 perturbed networks for each tumor-specific network with 10% random edge removal. The selected configuration achieved a top-1 accuracy and MRR of 1.00, and a cosine gap of 0.92 (mean cosine similarity of 0.96 for positive pairs and 0.04 for negative pairs). (e) The test set yields top-1 accuracy and MRR of 1.00, and a cosine gap of 0.90 (mean cosine similarity of 0.96 for positive pairs and 0.06 for negative pairs). (f) Pareto front of clustering solutions (147 non-dominated of 2,698 solutions; solutions with identical scores grouped). Grey lines show Pareto solutions, and the shaded band shows the range of each objective, and colored lines show the extreme solution for each objective and the solution closest to the ideal point (1,1,1,1). Normalized scores of the selected solution were 0.75 for stability, 0.99 for cluster size balance, 0.77 for k-core concordance, and 0.95 for similarity gap.

We identified 40 nodes shared by all RWR-only tumor-specific networks (**Fig. 2b**), corresponding to approximately 15.9% of a tumor-specific network given that the mean tumor-specific network size is 252 nodes (**Supplementary Fig. 1a**). Additionally, 45, 18, and 39 nodes were shared across ≥90% to <100%, ≥75% to <90%, and ≥50% to <75% of the networks, respectively (**Fig. 2b**). This repeating node effect is not seen in the permutation-based approach with the most frequent nodes being TP53, PTEN, and RNF123 occurring in 35.12%, 34.58%, and 32.7% of graphs, respectively (**Supplementary Fig. 1b**). Edges carry another limitation since the RWR-only tumor-specific graphs have 6436 edges on average because of the hub bias, making them infeasible for downstream analysis, while with permutation-based RWR, the average edge count dropped to 533 (**Supplementary Fig. 1a**). Consistent with the reduced number of shared nodes in tumor-specific graphs obtained with permutation-based RWR, both node- and edge-level overlap coefficients differed significantly between the permutation-filtered and RWR-only tumor-specific network sets (**Fig. 2c**). Permutation-filtered networks therefore reflect the alterations of individual tumors rather than a shared hub-dominated core, providing a more suitable basis for graph embedding and stratification.

### InfoGraph learns discriminative representations of tumor-specific networks

Because no ground truth exists for tumor network embeddings, we evaluated whether InfoGraph preserves tumor identity under structural perturbation. Positive pairs consisted of an original tumor network and one of its edge-perturbed versions, and negative pairs consisted of a perturbed network and an original network of other tumors. Hyperparameter configurations were ranked on the validation set by top-1 retrieval accuracy, mean reciprocal rank (MRR), and cosine similarity gap between positive pairs and negative pairs (see Methods) in the given order. Many configurations reached the maximum top-1 accuracy and MRR of 1.0, retrieving the original network of every perturbed network (**Fig. 2d**). We, therefore, selected the configuration with the largest cosine similarity gap among them, which favors embeddings that both keep each perturbed network close to its original and separate networks of different tumors (**Fig. 2d**). On the held-out test set, the selected configuration showed a clear separation between the cosine similarity distribution across the positive and negative pairs, with mean cosine similarities of 0.96, and 0.06, respectively (**Fig. 2e**). Minimal overlap between the two distributions and concentration of positive pair similarities near 1 indicates InfoGraph derived embeddings’ ability to distinguish between different tumor-specific networks.

### Multi-objective selection integrates stability, balance, and network-based concordance

We systematically evaluated combinations of dimensionality reduction and clustering methods by using four objectives and identified the Pareto-optimal solutions (see Methods), from which we selected the one closest to the ideal point (1,1,1,1), for cluster stability, size balance, k-core concordance, and similarity gap, respectively (**Fig. 2f**).

The selected solution stratified all 373 primary tumor samples into 17 clusters with UMAP dimensionality reduction and affinity propagation clustering. We examined whether the identified clusters differed in their demographic composition (**Fig. 3a**). Neither sex nor age distributions differ significantly across clusters (Fisher’s exact test, p-value 0.86; Kruskal–Wallis test, p-value 0.0535). To characterize the network properties underlying the selected tumor stratification, we compared graph-level topological features, including node count, average degree, diameter, and average clustering coefficient across identified clusters (**Fig. 3b**). All five features differed significantly between clusters (Kruskal–Wallis test, BH-adjusted P < 0.05). Although these differences are consistent with the topology-sensitive architecture of InfoGraph, we tested whether the clustering is driven solely by global network properties. Indeed, a topology-only k-means baseline showed limited agreement with the InfoGraph-derived partition (ARI = 0.04, **Supplementary Fig. 2**), suggesting that the learned graph representations capture information not readily reproduced by the evaluated global topology metrics.

**Figure 3.**
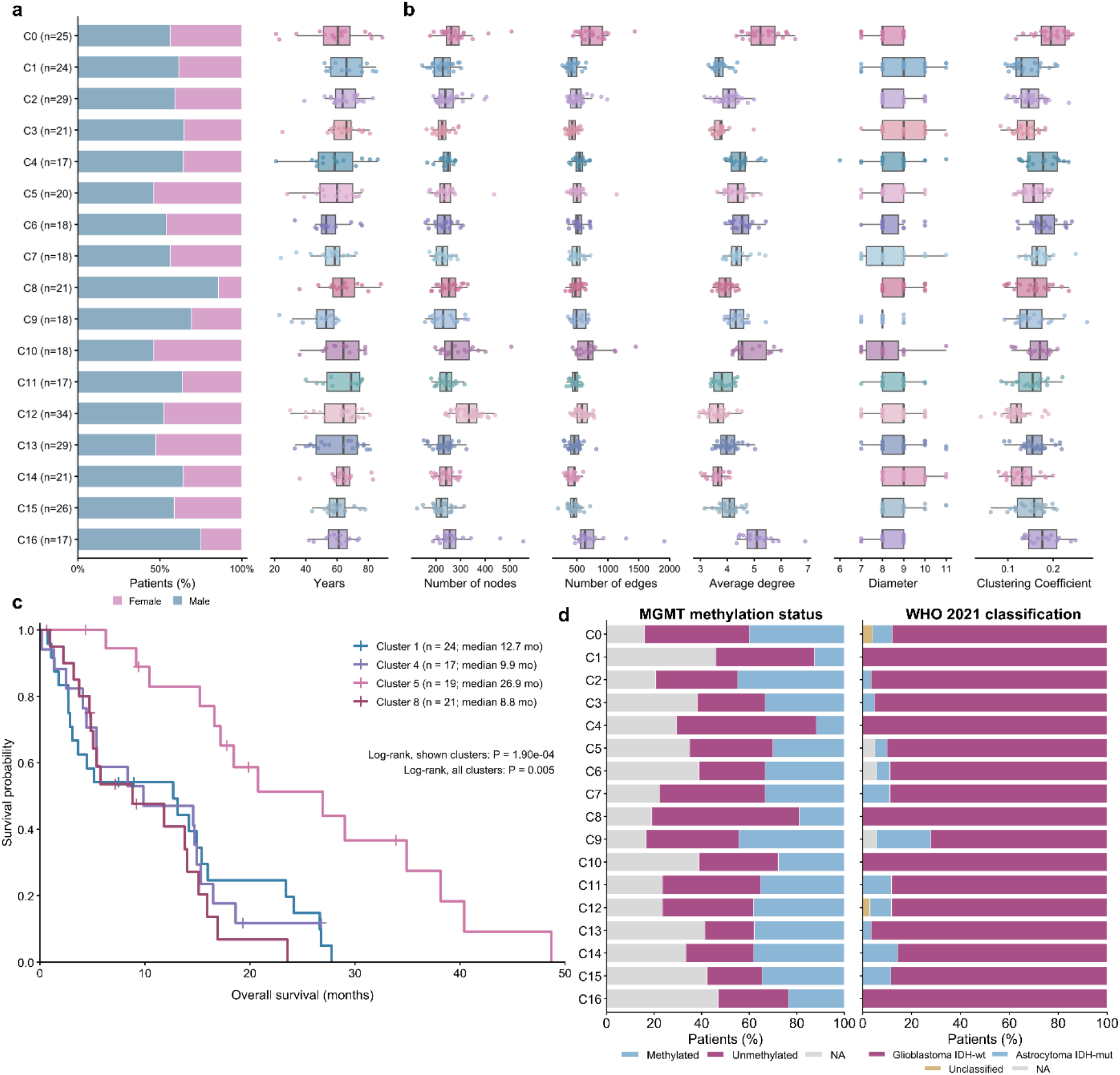
Clinical characteristics, network topology, and overall survival across tumor clusters. (a) Sex distribution and age at diagnosis by cluster, computed for patients with recorded values; cluster sizes (n) give the total number of tumors assigned to each cluster. (b) Distributions of node count, edge count, average degree, diameter, and clustering coefficient of the tumor networks in each cluster. (c) Kaplan-Meier curves for cluster 5 and the three clusters that differed significantly from it (cluster 5: versus cluster 1 (P = 0.015), cluster 4 (P = 0.033), and cluster 8 (P = 0.0023)). The legend gives the number of patients with survival data and the median overall survival per cluster. Global log-rank P across all 17 clusters = 0.005. Overall survival was missing for one patient each in clusters 5, 6, and 9; these patients were excluded. (d) MGMT promoter methylation status and WHO 2021 diagnostic category by cluster. NA indicates tumors absent from the source dataset or with a missing value; “Unclassified” is a category of the source dataset.

### Network-Derived GBM Clusters Exhibit Distinct Survival Characteristics

To investigate the clinical and biological relevance of the identified network-based clusters, we first evaluated overall survival across the 17 clusters. The survival analysis identified three statistically significant pairwise comparisons, all involving Cluster 5, which exhibited the longest median overall survival of 26 months in all 17 clusters. Specifically, Cluster 5 showed significantly longer survival than Clusters 1, 4, and 8, whose median survival times were 12, 9, and 8 months, respectively (**Fig. 3c**), suggesting that clustering based on tumor-specific network topology can distinguish patient subgroups with different survival outcomes, despite the absence of survival information during representation learning, clustering, and optimal solution selection. MGMT promoter methylation status is considered to be one of the determinative factors for responding to temozolomide (TMZ) treatment (31). Consistent with the survival results, cluster-8 and cluster-4 have the highest proportions of MGMT unmethylated tumors (61.9% and 58.8%), a known marker for poor response to TMZ, suggesting that the network-based clusters capture clinically relevant molecular differences (**Fig. 3d**). Since the original TCGA-GBM annotations were revisited with the 2021 WHO classification of central nervous system tumors, we further examined the cluster compositions using the updated annotations provided by (34). Following reclassification, the majority of the tumors in our dataset (92%) were categorized as glioblastoma IDH wild-type, which remained the predominant diagnostic category across all 17 clusters (**Fig. 3d**). Clusters 1, 4, and 8, which exhibited significant pairwise differences in survival compared with Cluster 5, consisted solely of glioblastoma IDH-wildtype tumors. Most tumors in Cluster 5 were also reclassified as glioblastoma IDH-wildtype (90%), while 5% were classified as IDH-mutant astrocytomas. Therefore, the longer survival observed in Cluster 5 is unlikely to be explained solely by the presence of IDH-mutant astrocytomas.

### Cluster k-core Networks Reveal Pathway Enrichment and Selective Drug Proximity

To investigate the clusters and their differences better, we constructed a k-core network for each cluster (see Methods). We observed that the majority (79%) of tumor-specific networks were closer to their own cluster’s k-core network than to those of any other cluster (**Fig. 4a**). We utilized Leiden communities detected on each k-core network and their over-representation (ORA) to test their association with MSigDB hallmark dataset (see Methods). The analysis revealed distinct pathway enrichment profiles across the identified clusters (**Fig. 4b**). The enrichment of Wnt/β-catenin signaling in the k-core networks of Clusters 1, 4, and 8 is associated with their significantly shorter survival compared with Cluster 5, given the established role of this pathway in promoting glioblastoma proliferation, invasiveness, and treatment resistance through the regulation of glioblastoma stem cells (GSCs) (35, 36). Compared with Cluster 5, Cluster 1 exhibited enrichment of TGF-β and IL6/JAK/STAT3 signalling. STAT3 phosphorylation is known to suppress cellular senescence, which enhances malignancy (37). Mutations on TGF-β, which is a tumor suppressor, can contribute to uncontrolled proliferation (37). Both pathways are shown effective in glioblastoma invasion, cellular plasticity, and the maintenance of glioma stem cells, and their dysregulation may contribute to aggressive tumor phenotypes (37, 38). Cluster 4 was uniquely enriched for Notch signaling, another pathway involved in glioma stem cell maintenance and therapeutic resistance, which is coherent with the short median survival time of Cluster 4 with 9.86 months (38). Network proximity analysis between the k-core networks and drugs (see Methods) prioritized topotecan for cluster-1 and cluster-12 with z-scores of -6.52, and -4.72, respectively (**Fig. 4c**). Topotecan had previously been proposed for glioblastoma on independent grounds. As a topoisomerase I inhibitor, it traps TOP1 in topoisomerase cleavage complexes (TOPccs) which results in topoisomerase DNA–protein crosslinks (TOP-DPCs) (39). Topotecan has been shown to reduce cell viability and induce apoptosis in patient-derived GBM cells in vitro (40) Patient-derived GBM organoids with unmethylated MGMT promoters showed higher sensitivity to topotecan compared to methylated organoids shown by decreased viability (41). However, phase II trials using topotecan with radiotherapy or pazopanib failed with no significant survival outcome or limited efficacy (42, 43). These failures were largely attributed to systemic toxicity and insufficient drug delivery (43, 44). Our topology-based recovery of topotecan is consistent with TOP1 being a biologically relevant target for this disease.

**Figure 4.**
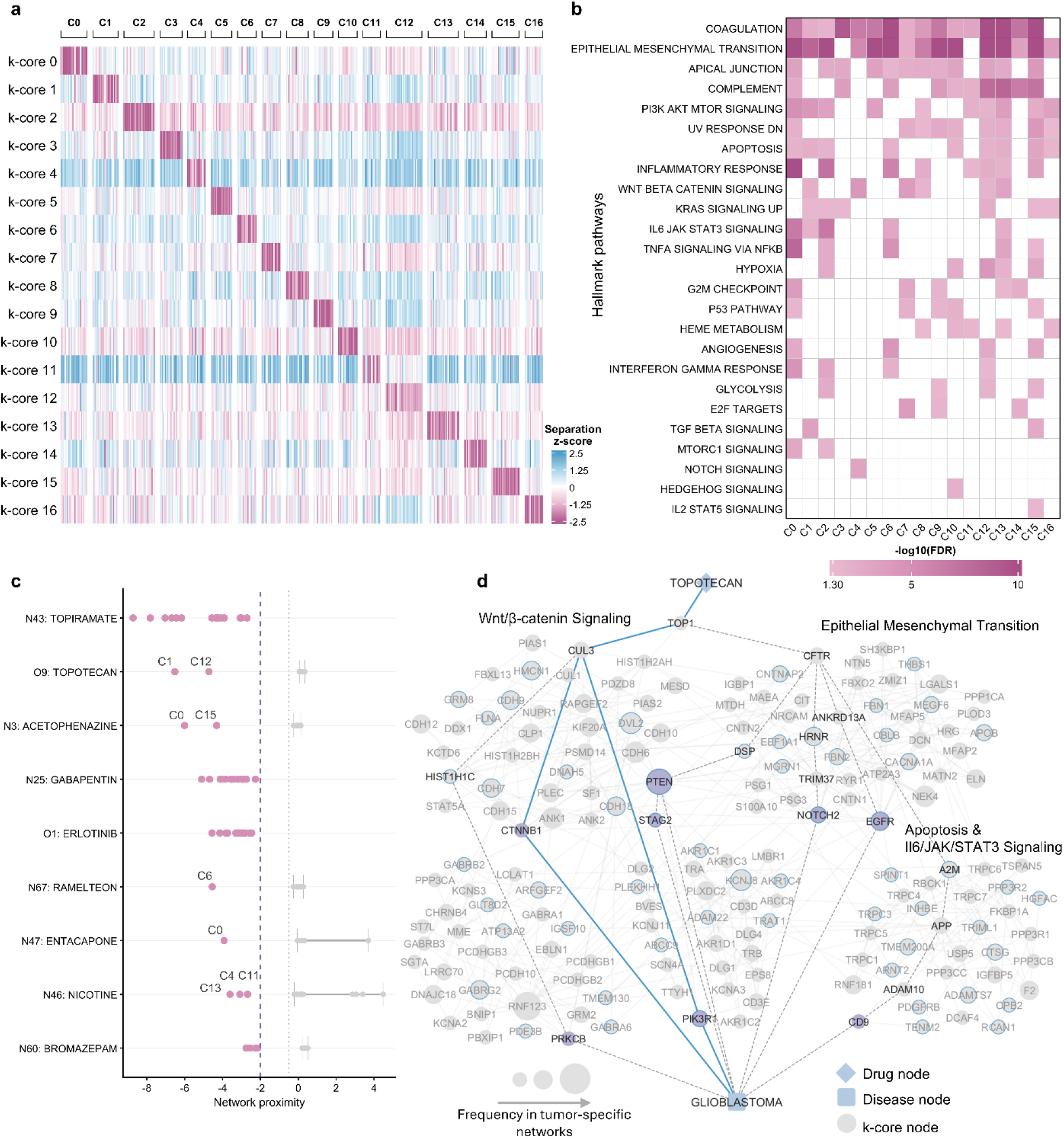
Cluster k-core networks reveal pathway enrichment and selective drug proximity. (a) Network separation between individual tumor networks (columns) and the 17 cluster k-core networks (rows), which are extracted using the third quartile of node coreness in the cluster. Separation scores were standardized within each tumor across the 17 k-cores. Lower z-scores indicate greater relative proximity. (b) MSigDB Hallmark over-representation analysis of Leiden communities within each cluster k-core, using the union of genes across all tumor networks as background. For pathways significant in several communities of a cluster, the lowest FDR is shown. (c) Network proximity z-scores of drug groups to each cluster k-core, relative to the random closest distances. Drugs with identical target sets were grouped and labeled by their first drug; N, nervous system drugs; O, antineoplastic drugs. Shown are drug groups with at least one cluster having a proximity score ≤ -2.0 (left of the dashed line) and all remaining clusters with z-score ≥ -0.5 (right of the dotted line). (d) The k-core network of cluster 1 contains 371 nodes and 986 edges, partitioned into 14 Leiden communities. Shown are the communities traversed by shortest paths from topotecan’s target to the glioblastoma-associated genes (purple; direct neighbors of the glioblastoma node in PrimeKG). Dashed edges trace these paths; blue edges mark the shortest of them. A blue border indicates proteins mutated in at least one tumor in cluster 1; node size reflects frequency across tumor networks in cluster 1.

We investigated topotecan’s relative position to glioblastoma on cluster 1 k-core network by introducing glioblastoma node which is fetched from PrimeKG (45) with its direct associations in the k-core network (**Fig. 4d**). We traced the paths from TOP1, the target of topotecan, to all proteins that are in direct association with glioblastoma, the shortest path length was three edges (**Fig. 4d**). We also observed that all identified paths contain at least one node that we introduced through network propagation rather than comprising solely nodes with mutations, which highlights the network propagation’s effect of uncovering indirect relationships on mutationally heterogeneous diseases like glioblastoma.

To identify drug combinations with potential as novel GBM therapeutics, we applied a network-based drug combination design strategy to a panel of nervous system drugs and antineoplastics (46) (see Methods). The combinations consisting of a nervous system drug and an antineoplastic drug showing proximity scores of z ≤ -2, and separation score of s ≥ 0 are kept for this analysis so that the drugs target modules of the disease while remaining topologically separated from each other or called as complementary exposure (**Fig. 5a**). Among these pairs, we selected sorafenib and pimozide for further investigation (**Fig. 5b**). Sorafenib is a multikinase inhibitor of the RAF/MEK/ERK cascade and of the receptor tyrosine kinases VEGFR1-3, PDGFR-β, c-KIT, FLT3 and RET, which suppresses tumor cell proliferation and angiogenesis (47). Given the extensive vascularization of GBM, such multitarget anti-angiogenic agents have been considered promising (48), and sorafenib showed anti-glioma activity in vitro and in vivo (49). However, sorafenib-containing combinations failed in GBM trials because of dose-limiting toxicity and limited efficacy (50–52), attributed to redundant angiogenic pathways and poor blood-brain barrier penetration (48).

**Figure 5.**
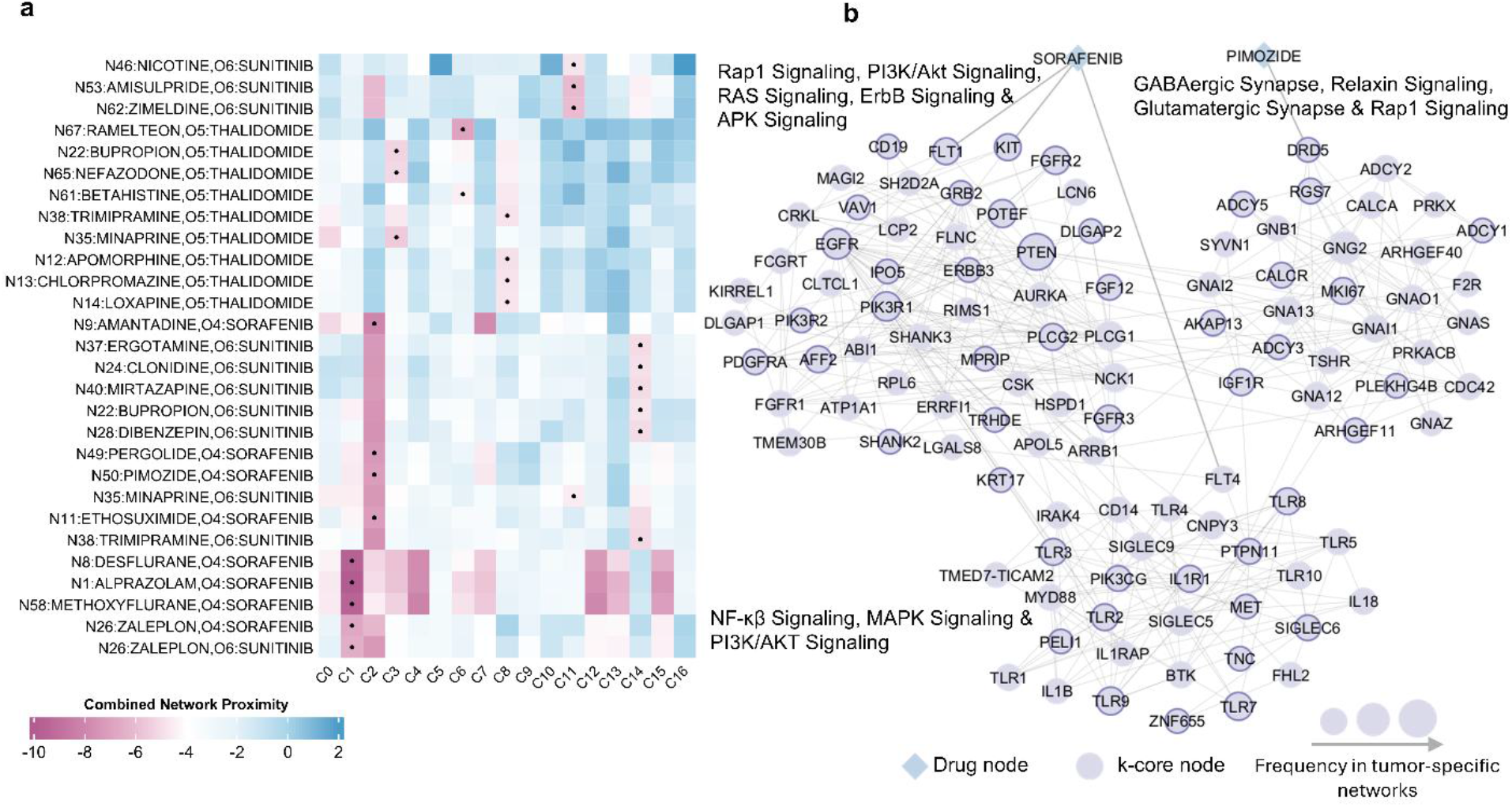
Complementary drug pairs with cluster-specific network proximity. (a) Each row shows a nervous system drug paired with an antineoplastic drug. Each cell gives the sum of the two drugs’ network proximity z-scores for that cluster. The heatmap includes pairs that met the complementary exposure criteria in exactly one cluster. A dot marks the cluster in which the pair meets complementary exposure criteria. (b) Pimozide and sorafenib targeting the k-core of cluster 2 (419 nodes, 1,634 edges, 14 Leiden communities). Shown are communities containing at least one target of either drug, labelled with their top enriched KEGG pathway. The targets of the two drugs fall in distinct communities, consistent with complementary exposure. Blue borders indicate genes mutated in at least one cluster 2 tumor; node size reflects frequency across cluster 2 tumor networks.

Pimozide is an antipsychotic used for Tourette syndrome, delusional disorders, and treatment-resistant tics (53), and it antagonizes dopamine D2-family and 5-HT7 serotonin receptors (54). GBM cells express the 5-HT7 receptor, whose signaling has been linked to tumor growth, although recent models support a tumor-suppressive rather than growth-promoting function (54–56). Additionally, pimozide disrupts lysosome-based lipid metabolism, causing glioma cell death (57, 58). Resistance to pimozide through increased glutamine uptake can be overcome by combining it with glutamine metabolism inhibitors, which killed GBM cells in vitro and in vivo (58). Complementary exposure framework predicted these two drugs for cluster 2’s k-core network (**Fig. 5a-b**). Sorafenib targets were distributed across two communities enriched in growth factor-mediated signaling pathways, including RAS, ErbB, MAPK and PI3K/AKT signaling, as well as inflammatory signaling through NF-κB, while the target of pimozide was located in a distinct community enriched in GABAergic and glutamatergic synapses as well as Relaxin and Rap1 signaling (**Fig. 5b**). Targets of those drugs are found in distinct communities with distinct functional associations, suggesting that the two drugs may perturb different functional neighborhoods as expected from complementary exposure.

## Discussion

In this study, we developed an unsupervised framework for tumor stratification that reconstructs a network for each tumor from its sparse somatic mutations and learns graph level representations of these networks. Representing each tumor by its own network, rather than by its mutated genes or propagation scores alone, allows tumors to be compared through the organization of their networks. By combining permutation-filtered network propagation, graph representation learning, and multi-objective clustering solution selection, we obtained a stable and balanced clustering solution without using clinical information or predefined subtype labels, avoiding outcome dependent selection. Finally, cluster level core networks allowed us to interpret the cluster characteristics and prioritize drug candidates.

Our framework shares its starting point with NES (6) and NBS (10) NBS clusters network propagated somatic mutation profiles through network-regularized non-negative matrix factorization and consensus clustering, and NES constructs patient representations from embeddings of individual mutated genes. In both, each tumor is a vector over a shared interactome. Our framework instead reconstructs a network for each tumor and learns their graph-level representation, including interactions among both mutated and propagation-introduced proteins. Whereas set-based similarity measures quantify the overlap between sets of genes or network components, this representation can capture similarities in network organization. This is important because permutation-filtered networks share few proteins (median node overlap 0.03), leaving little for set-based comparisons to work with. Moreover, unlike the supervised extensions of NBS (11) which uses subtype labels to guide network propagation, and NES, which sets the number of clusters from previously reported subtypes, our framework requires neither subtype labels nor a predefined number of clusters.

Two observations support the value of the learned representations. Clustering on global topological features did not reproduce the embedding-based clustering, indicating that the embeddings capture aspects of network organization not reflected by these metrics. In addition, InfoGraph matched every structurally perturbed network to its original, showing that the representations preserve tumor identity.

How much these representations capture depends on the networks they are learned from. Network propagation is a widely used strategy to amplify sparse mutation signals and find the hidden pathways in tumors (10–12). The interactome topology, however, while providing information can also introduce bias (9). Without correction, hub proteins appeared in most tumor networks, making the networks highly similar and masking inter-tumoral heterogeneity. Permutation-filtered networks removed this shared core while retaining frequently mutated GBM associated proteins, such as EGFR and TP53. These genes also entered the networks of tumors in which they were not mutated, reflecting propagation from other mutated proteins.

Clustering results strongly depend on clustering algorithms, the choice of dimensionality reduction, and hyperparameters (59). Rather than fixing these choices or the number of clusters in advance, we evaluated a large grid of solutions and selected among them by Pareto optimization over stability, size balance, and two network-based objectives. Solutions that maximized a single objective performed poorly on others, illustrating why a single criterion is insufficient. Because no objective used survival, age, or subtype information, the clinical associations of the selected partition provide an independent evaluation rather than a consequence of the selection.

The identified clusters tested against established clinical factors, age and sex, and showed no significant associations, but they differed in overall survival, with cluster 5 surviving markedly longer than clusters 1, 4, and 8. It is important to note that in Cluster 5 not all tumors are IDH-wildtype, but they remain a minority class, thus not affecting the survival results greatly.

Graph-level embeddings are less interpretable than gene-level features. Cluster k-cores partly address this: Most tumor networks were closest to their own cluster’s k-core; thus the k-cores can be used to characterize clusters. The k-cores also link clusters to known biology: WNT/β-catenin signaling, implicated in GBM proliferation and invasion (35, 36), was overrepresented in clusters 1, 4, and 8, which had significantly shorter survival than cluster 5. The k-cores also enabled the prioritization of therapeutic candidates through network proximity and complementary exposure analyses. Topotecan, sorafenib and pimozide have previously demonstrated antitumor activity in experimental GBM models (40, 41, 49, 58). The target of topotecan, TOP1, is introduced to the cluster 1 k-core network by network propagation, highlighting the need for extending tumor representation beyond directly mutated proteins.

As with any computational framework, our study has limitations that point to clear next steps. The framework was evaluated in a single cohort; because it requires only mutation profiles and a reference interactome, it can be applied directly to independent datasets such as AACR Project GENIE (60). In the absence of a ground truth for tumor network embeddings, we assessed them through structural perturbation; perturbations of mutation profiles, such as removing or exchanging seeds, would complement this test. The framework currently uses somatic mutations from tumors with moderate mutation counts, and extending it to hypo- and hypermutated tumors and to other molecular layers, such as transcriptomic or proteomic data, is a natural extension. Finally, the drug candidates are network-based hypotheses that motivate experimental testing in subgroup-matched models.

Overall, our findings suggest that combining tumor-specific network reconstruction with graph representation learning provides a promising framework for linking individual molecular alterations to tumor stratification, biological interpretation, and hypothesis-driven therapeutic prioritization.

## Methods

### Data preprocessing for tumor mutation profiles and HIPPIE interactome

Somatic mutation data were obtained from the TCGA PanCancer Atlas TCGA-GBM cohort. Mutation records were filtered according to their annotated functional consequences to obtain nonsynonymous and potentially protein-altering variants. Mutations annotated exclusively in noncoding or untranslated regions were excluded. Samples containing fewer than 20 mutations (hypo-mutated) or more than 500 mutations (hypermutated) were excluded to remove samples that might interfere with RWR due to low or high counts of seeds, respectively. An additional filter to obtain only the primary tumor samples was then applied, and 373 tumor samples were used for downstream analysis.

Human Integrated Protein-Protein Interaction rEference (HIPPIE) (61) interactome version 2.3 is utilized. Self-loops and isolated nodes are removed from the dataset, and the remaining 19426 nodes and 773581 edges are used as the reference interactome in this study.

### Tumor-specific network reconstruction via Random Walk with Restart (RWR) coupled with degree-preserving permutation filtering

For an interactome G=(V,E), let p⁽⁰⁾ be the seed vector derived directly from tumors’ mutation profiles, which retain only protein-changing mutations. At iteration t, Random Walk with Restart updates the probability vector as:

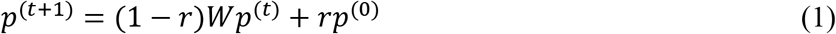

where r is the restart probability, and W is the normalized transition matrix. The algorithm terminates when the converged node visit probabilities are achieved. The solution of the algorithm is the whole interactome with probabilities on nodes. We solved the RWR on each tumor separately with its own mutation profiles with damping factor 0.85, and default convergence. We call those node probabilities as the empirical probabilities. We then apply a degree-preserving interactome rewiring 1000 times with igraph Graph.rewire where the edge swaps equal to the number of edges in the interactome (773,581) per rewiring, and on those 1000 rewired interactomes we solve RWR for each tumor with its own mutation profiles. We then, with the same approach in (13), for every node in each tumor, counted scores that are lower than the empirical score. Genes with counts ≥ 990 were considered random-walk significant. An induced subgraph was constructed from these selected nodes, and its largest connected component was identified. The tumor’s original mutation seed genes were then reintroduced, and the final tumor-specific network was constructed as the induced subgraph of the original interactome containing these genes. By utilizing a stringent cutoff like 990, we aimed to eliminate nodes whose presence in the high-ranking node list was due only to their accessibility. To compute the tumor-specific subgraphs, we utilized igraph’s induced_subgraph with implementation = auto, and we calculated connected components of that subgraph with connected_components with mode=weak.

### Generating train, validation, and test splits and tuning InfoGraph

To obtain representations of tumor-specific networks, we adapted InfoGraph, an unsupervised graph representation learning framework based on maximizing mutual information between graph-level representations and representations of local substructures (27). Each protein in tumor-specific networks is assigned a node feature of 64 dimensions encoding protein identity and a binary indicator of that protein being a mutated protein in that tumor’s mutation profile. Given the lack of an established ground truth, we designed a limited perturbation-based validation and testing scheme to assess the suitability of InfoGraph for tumor-specific network representation learning rather than to establish its broader generalizability. For hyperparameter tuning and performance assessment, 100 perturbed networks were generated for each tumor-specific network by randomly removing 10% of its edges. For each tumor-specific network, 30 of the networks served as the validation set, while 70 of them served as the test set. For each hyperparameter combination, the model is trained with tumor-specific networks, and the validation set is then fed into the frozen model to obtain its embeddings. The hyperparameter combination is assessed with the cosine similarity difference between positive and negative pairs, top-1 accuracy, and mean reciprocal rank (MRR). Let *G_i_* be the tumor-specific network, and *G*′*_i_^r^* be the r-th perturbation of *G_i_* in the validation set. A positive pair *p* consists of an original tumor network and one of its perturbations in the validation set, whereas a negative pair *n* consists of a perturbed network and another original network from a different tumor. Given ℎ*_i_* is the representation vector of *G_i_* and ℎ′*_i_^r^* is that of *G*′*_i_^r^*, cosine similarities between a positive pair and a negative pair are defined as:

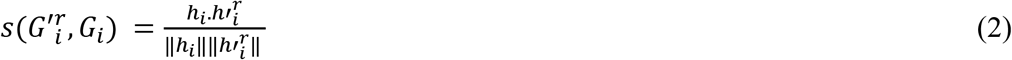

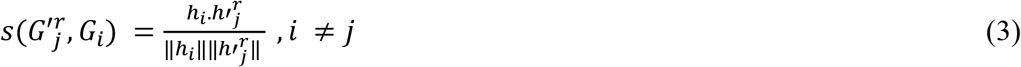

respectively. Cosine gap is defined as:

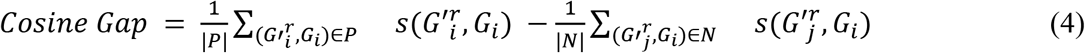

where *P* is the whole set of positive pairs and *N* is the whole set of negative pairs. Each hyperparameter combination is additionally assessed using top-1 accuracy, defined as the proportion of perturbed networks for which the correct original network had the highest cosine similarity, and MRR, defined as the average reciprocal rank of the correct original network among all original networks. We then ranked all combinations by ordering them first by top-1 accuracy, then MRR, and finally cosine gap. We divided the tunable parameters into two sets to reduce the number of combinations (**Supplementary Fig. 3**). The first set, including the number of GCN layers (2, 3, 4, and 5), hidden dimensions (16, 32, and 64), and learning rates (0.0001, 0.0005, 0.001, and 0.005), was evaluated while keeping the node identity encoding dimension, batch size, and prior regularization settings fixed. Performance is measured at predefined training epochs. In the second set, the best-performing combination is fixed while the protein identity encoding dimension (16, 32, and 64), batch size (32, 64, and 128), and prior regularization settings were investigated (**Supplementary Data 1**). The selected configuration consisted of two GCN layers, 64 hidden dimensions, a 64-dimensional protein identity encoding, a learning rate of 0.005, a batch size of 64, and 100 training epochs, without prior regularization.

### Parameter search and parallel execution

For each dimensionality-reduction and clustering method, a grid of user-defined hyperparameter values was specified, and all combinations were evaluated. We have evaluated 511700 combinations (**Supplementary Table 1**). Each reducer parameter setting, together with all clustering parameter combinations applied to its embedding, formed one job, and jobs were run in parallel. Jobs were distributed across worker processes with ProcessPoolExecutor from the Python standard library.

### Dimensionality reduction and clustering

Tumor-level embeddings (64-dimensional) were projected into a low-dimensional space with UMAP (62) or t-SNE (63). UMAP was run with umap-learn and t-SNE with scikit-learn. Each job used a single hyperparameter setting of one reducer from the user-defined grid. Because the t-SNE objective is non-convex and the result depends on initialization, t-SNE was run repeatedly for each parameter setting. The embedding with the lowest final Kullback–Leibler (KL) divergence was kept. Runs were repeated until two consecutive runs failed to improve on the lowest KL divergence observed so far, up to a maximum of 100 runs. Runs that returned a non-finite KL divergence were discarded. All clustering parameter combinations were then applied to each resulting embedding.

Each low-dimensional embedding was clustered with HDBSCAN (64, 65) or Affinity Propagation (66). HDBSCAN was run with the hdbscan package and Affinity Propagation with scikit-learn. When HDBSCAN soft clustering was used, each tumor was assigned to the cluster with the highest membership probability. Tumors with zero membership probability in each cluster were labelled as noise. The selected solution in this study utilized UMAP with n_neighbours = 100, init = ‘pca’, min_dist = 0.4, local_connectivity = 30, and random_state = 123, and followed by affinity propagation with damping = 0.7, max_iter = 10000, convergence_iter = 60, and random_state =42.

### Cluster filtering, evaluation and Pareto front

Clustering solutions with fewer than 3 or more than 30 clusters and data points that are labelled as noise were discarded. The lower cutoff is applied in accordance with the defined GBM subtypes (30), and with more than 30 clusters the cluster sizes became too small for reliable downstream analysis. All eligible configurations were then grouped into 2698 groups with identical scores in ARI, adjusted mutual information (AMI), normalized Shannon entropy, and median cluster size, ensuring the same partition. To find the non-dominated solutions using Pareto, we defined four metrics: cluster stability, cluster size balance, k-core concordance, and network similarity gap.

Cluster stability of each clustering solution was assessed with the adjusted Rand index (ARI) computed with scikit-learn. For each solution, 15% of tumors were randomly removed from the low-dimensional embedding, and this was repeated 50 times. Each subsample was re-clustered with the same algorithm and parameters as the original solution, without recomputing the dimensionality reduction. ARI was computed between the labels of each subsample and the original labels of the same tumors. The median of ARI across iterations was recorded to obtain a cluster stability metric. Tumors removed in that subsample were dropped from the original solution before comparison. Noise was kept as a separate label in these comparisons. Subsamples were drawn with numpy’s random number generator, seeded with the iteration index, making the subsamples reproducible and identical across all solutions.

The cluster size balance is calculated with Shannon entropy using the entropy package in the Scipy.stats module. The entropy of the distribution of tumors across clusters was normalized by the maximum entropy, *ln* (*K*), where *K* denotes the number of non-noise clusters.

k-core concordance score measures the network-level coherence of a clustering solution by assessing the extent to which embedding-based cluster assignments are supported by proximity to cluster-representative k-core networks in the original network space. We represent each cluster by its k-core network. An aggregate network was constructed by taking the union of the tumor-specific networks assigned to that cluster by putting an occurrence cutoff on nodes. A node must be in at least two tumor samples’ networks to be in the aggregated network, while all observed edges between those nodes from the tumor-specific networks are kept. We then applied networkx’s core_number and k_core functions to obtain third quantile coreness k-core networks for each cluster separately. We then measured the network separation scores (67) of each k-core to each tumor by following the equation:

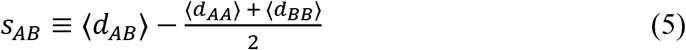

Where *A* is the node set of k-core network, *B* is the node set of tumor-specific network, *d_AA_* and *d_BB_* are the shortest distances between nodes within set A and B, respectively. *d_AB_* measures the shortest paths between set A and B and becomes zero if two sets share a node. The smaller the separation metric *s_AB_*, smaller the network separation. Let *G_i_* be the tumor-specific network of tumor i, *c_i_* be its cluster assignment, and *C_c_* is the cluster k-core network of a cluster. We calculated the k-core concordance of a clustering solution as:

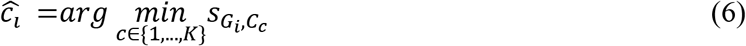

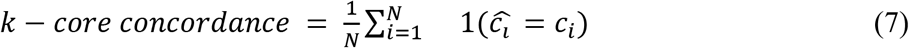

Where *ĉ_i_* is the cluster label with the minimum separation value for tumor-specific network *G_i_*, *K* is the total cluster count, and *N* is the tumor sample size.

The network similarity gap measures the difference between the node level similarity of tumor-specific networks within a cluster and that of tumor-specific networks between the clusters per clustering solution. We calculated the Jaccard similarity between all pairwise combinations of tumors using tumor-specific networks. We then defined two sets on all pairwise combinations: Jaccard indices between networks of the same cluster *W* and the remainings are the Jaccard indices between the tumor-specific networks where each network is the member of a separate cluster *B*. The network similarity gap is therefore calculated as:

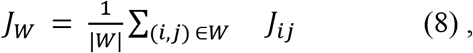

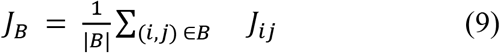

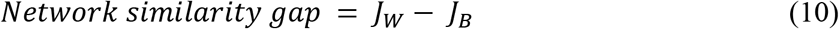

Among the 2,698 clustering solutions, 147 were identified as Pareto-optimal based on the four-evaluation metrics. Each metric was then min–max normalized across all 2,698 solutions. The final clustering solution was selected as the Pareto-optimal solution with the smallest Euclidean distance to the ideal point (1, 1, 1, 1) in the normalized objective space.

### Leiden community-level MSigDB hallmark over-representation analysis (ORA)

The Leiden communities are detected on each k-core cluster network separately by setting objective_function = modularity, and n_iterations =2 with Python igraph’s community_leiden function. ORA was performed for Leiden communities using the MSigDB Hallmark gene sets (68). Each community is tested using a one-sided hypergeometric test implemented in the scipy.stats.hypergeom module. The background gene set is set to the union of proteins across all tumor-specific networks. P-values were adjusted for multiple testing using the BH correction separately for each community. Pathways with an FDR < 0.05 and an overlap of at least three proteins were considered significantly enriched. Solely for **Fig. 5b**, ORA analysis is performed using the KEGG (69) database using EnrichR (70) to give more explanatory space for the module connected to the nervous system drug module.

### Drug proximity on antineoplastic and nervous system drugs

We gathered the antineoplastic drugs from OncoTargets (71), and nervous system drugs from WHO Collaborating Centre for Drug Statistics Methodology (72). The target list for drugs are fetched from OpenTargets mechanism_of_action dataset, and only drugs classified as maximumClinicalStage = APPROVAL in the drug_molecule dataset were filtered, an additional inhibitor filter was applied for antineoplastic drugs (73). All drugs are filtered with respect to their blood-brain barrier permeability using B3DB (74). For the downstream analysis, 206 nervous system drugs and 13 antineoplastic drugs are used. We utilized the proximity approach introduced in (75) to quantify the proximity of drug targets to each cluster’s k-core. Let *S* be the k-core nodes, and *T* be the drug targets; *d*(*s*, *t*) represents the shortest path length between proteins *s* and *t* in the reference interactome. The closest distance, *d_c_*(*S*, *T*), is defined as the average, across all drug targets, of the shortest path length from each drug target to its nearest k-core protein:

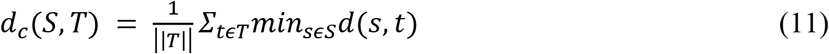

A reference distance distribution was generated by repeatedly sampling random protein sets matched to the original k-core proteins and drug targets in terms of size and degree distribution. The relative network proximity, *z_c_*(*S*, *T*), was calculated as:

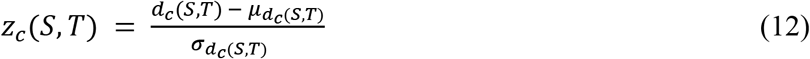

where *μ_d_c_(S,T)_* and *σ_d_c_(S,T)_* denote the mean and standard deviation of the reference distance distribution, respectively. Negative z-scores indicate that drug targets are closer to the k-core proteins than expected by chance. As shown in (75), we also utilized *z_c_* ≤ −2 to distinguish proximal drug-disease associations.

Network representations in **Fig. 4b**, and **Fig 5b** are visualized with Cytoscape (76). During shortest path calculation from drug target to disease node in **Fig. 4b**, we excluded the nine longest genes from cluster k-core networks as in (77).

### Complementary exposure

Between the drugs that are proximal to a cluster with *z_c_* < −2 simultaneously, a network separation metric is calculated as in Eq. 5. The drug pairs, consisting of an antineoplastic drug and a nervous system drug, then required to have *s_AB_* ≥ 0 to meet complementary exposure requirement (46). Of those pairs, we evaluated the ones that are unique to a cluster.

## Availability of data and materials

The results shown here are based on data generated by the TCGA Research Network. The glioblastoma dataset analyzed during the current study is maintained by The Cancer Genome Atlas (TCGA) and publicly available as TCGA-GBM, PanCancer Atlas. Data were obtained through cBioPortal for Cancer Genomics through the following link https://www.cbioportal.org/study/summary?id=gbm_tcga_pan_can_atlas_2018 (78–80). All packages used in this study with the version information are provided in **Supplementary Table 2**. Codes utilized in this study are at https://github.com/netlab-ku/Tumor-Stratification.

## Authors’ contributions

Conceptualization and Supervision: N.T. Data curation: I.I.D. and N.T. Formal analysis, Methodology: I.I.D, L.H. and N.T. Visualization: I.I.D., and N.T. Writing, original draft: I.I.D., L.H., and N.T. Writing, review and editing: I.I.D., L.H., and N.T.

## Reference list

1. Barabasi AL, Gulbahce N, Loscalzo J. Network medicine: a network-based approach to human disease. Nat Rev Genet. 2011;12(1):56–68.

2. Dansik A, Sarica S, Ozturk E, Tuncbag N. Extracellular matrix-driven patient stratification and network modeling reveal distinct molecular grades with potential clinical implications. NPJ Syst Biol Appl. 2026;12(1).

3. Lombardi V, Di Rocco L, Meo E, Venafra V, Di Nisio E, Perticaroli V, et al. PatientProfiler: building patient-specific signaling models from proteogenomic data. Mol Syst Biol. 2025;21(12):1845–65.

4. Leiserson MD, Vandin F, Wu HT, Dobson JR, Eldridge JV, Thomas JL, et al. Pan-cancer network analysis identifies combinations of rare somatic mutations across pathways and protein complexes. Nat Genet. 2015;47(2):106–14.

5. Vandin F, Upfal E, Raphael BJ. Algorithms for detecting significantly mutated pathways in cancer. J Comput Biol. 2011;18(3):507–22.

6. Liu C, Han Z, Zhang ZK, Nussinov R, Cheng F. A network-based deep learning methodology for stratification of tumor mutations. Bioinformatics. 2021;37(1):82–8.

7. Kumari S, Gujral S, Halder A, Panda S, Mathew B, Gupta P, et al. RCoxNet: A Deep Learning Framework Integrating Random Walk with Restart, Mutation, and Clinical Data for Cancer Survival Prediction. J Comput Biol. 2026:15578666261486475.

8. Giudice G, Chen H, Koutsandreas T, Petsalaki E. phuEGO: A Network-Based Method to Reconstruct Active Signaling Pathways From Phosphoproteomics Datasets. Mol Cell Proteomics. 2024;23(6):100771.

9. Arici MK, Tuncbag N. Unveiling hidden connections in omics data via pyPARAGON: an integrative hybrid approach for disease network construction. Brief Bioinform. 2024;25(5).

10. Hofree M, Shen JP, Carter H, Gross A, Ideker T. Network-based stratification of tumor mutations. Nat Methods. 2013;10(11):1108–15.

11. Zhang W, Ma J, Ideker T. Classifying tumors by supervised network propagation. Bioinformatics. 2019;35(14):2528.

12. Cowen L, Ideker T, Raphael BJ, Sharan R. Network propagation: a universal amplifier of genetic associations. Nat Rev Genet. 2017;18(9):551–62.

13. Pinheiro-de-Sousa I, Fonseca-Alaniz MH, Giudice G, Valadao IC, Modestia SM, Mattioli SV, et al. Integrated systems biology approach identifies gene targets for endothelial dysfunction. Mol Syst Biol. 2023;19(12):e11462.

14. Zou M, Li H, Su D, Xiong Y, Wei H, Wang S, et al. Integrating somatic mutation profiles with structural deep clustering network for metabolic stratification in pancreatic cancer: a comprehensive analysis of prognostic and genomic landscapes. Brief Bioinform. 2023;25(1).

15. Valerio M, Inno A, Zambelli A, Cortesi L, Lorusso D, Viassolo V, et al. Deep Neural Network Integrated into Network-Based Stratification (D3NS): A Method to Uncover Cancer Subtypes from Somatic Mutations. Cancers (Basel). 2024;16(16).

16. Gentili M, Martini L, Sponziello M, Becchetti L. Biological Random Walks: multi-omics integration for disease gene prioritization. Bioinformatics. 2022;38(17):4145–52.

17. Visona G, Bouzigon E, Demenais F, Schweikert G. Network propagation for GWAS analysis: a practical guide to leveraging molecular networks for disease gene discovery. Brief Bioinform. 2024;25(2).

18. Luo X, Zhang X, Su D, Li H, Zou M, Xiong Y, et al. Deep Clustering-Based Metabolic Stratification of Non-Small Cell Lung Cancer Patients Through Integration of Somatic Mutation Profile and Network Propagation Algorithm. Interdiscip Sci. 2025;17(4):948–69.

19. Liou K, Wang JP. Integrating genetic and gene expression data in network-based stratification analysis of cancers. BMC Bioinformatics. 2025;26(1):126.

20. Vanunu O, Magger O, Ruppin E, Shlomi T, Sharan R. Associating genes and protein complexes with disease via network propagation. PLoS Comput Biol. 2010;6(1):e1000641.

21. Dincer C, Kaya T, Keskin O, Gursoy A, Tuncbag N. 3D spatial organization and network-guided comparison of mutation profiles in Glioblastoma reveals similarities across patients. PLoS Comput Biol. 2019;15(9):e1006789.

22. Nakazawa MA, Tamada Y, Tanaka Y, Ikeguchi M, Higashihara K, Okuno Y. Novel cancer subtyping method based on patient-specific gene regulatory network. Sci Rep. 2021;11(1):23653.

23. Nelson W, Zitnik M, Wang B, Leskovec J, Goldenberg A, Sharan R. To Embed or Not: Network Embedding as a Paradigm in Computational Biology. Front Genet. 2019;10:381.

24. Li X, Ma J, Leng L, Han M, Li M, He F, et al. MoGCN: A Multi-Omics Integration Method Based on Graph Convolutional Network for Cancer Subtype Analysis. Front Genet. 2022;13:806842.

25. Kesimoglu ZN, Bozdag S. SUPREME: multiomics data integration using graph convolutional networks. NAR Genom Bioinform. 2023;5(2):lqad063.

26. Wu J, Chen Z, Xiao S, Liu G, Wu W, Wang S. DeepMoIC: multi-omics data integration via deep graph convolutional networks for cancer subtype classification. BMC Genomics. 2024;25(1):1209.

27. Fan-Yun Sun JH, Vikas Verma, Jian Tang. InfoGraph: Unsupervised and Semi-supervised Graph-Level Representation Learning via Mutual Information Maximization. International Conference on Learning Representations (ICLR)2020.

28. Petti M, Farina L. Network medicine for patients’ stratification: From single-layer to multi-omics. WIREs Mech Dis. 2023;15(6):e1623.

29. Gligorijevic V, Malod-Dognin N, Przulj N. Patient-Specific Data Fusion for Cancer Stratification and Personalised Treatment. Pac Symp Biocomput. 2016;21:321–32.

30. Xu C, Hou P, Li X, Xiao M, Zhang Z, Li Z, et al. Comprehensive understanding of glioblastoma molecular phenotypes: classification, characteristics, and transition. Cancer Biol Med. 2024;21(5):363–81.

31. Wen PY, Weller M, Lee EQ, Touat M, Khasraw M, Rahman R, et al. Glioblastoma in adults: A Society for Neuro-Oncology (SNO) and European Society of Neuro-Oncology (EANO) consensus review on current management and future directions. Neuro Oncol. 2025;27(11):2751–88.

32. Tunçbağ N. Framework for tumor stratification based on graph-level embeddings of tumor-specific networks. Created in BioRender: https://BioRender.com/tfji2nd; 2026.

33. Kinnersley B, Jung J, Cornish AJ, Chubb D, Laxton R, Frangou A, et al. Genomic landscape of diffuse glioma revealed by whole genome sequencing. Nat Commun. 2025;16(1):4233.

34. de Mendonca ML, Coletti R, Goncalves CS, Martins EP, Costa BM, Vinga S, et al. Updating TCGA glioma classification through integration of molecular data following the latest WHO guidelines. Sci Data. 2025;12(1):935.

35. Tompa M, Kalovits F, Nagy A, Kalman B. Contribution of the Wnt Pathway to Defining Biology of Glioblastoma. Neuromolecular Med. 2018;20(4):437–51.

36. Vilar JB, Christmann M, Tomicic MT. Alterations in Molecular Profiles Affecting Glioblastoma Resistance to Radiochemotherapy: Where Does the Good Go? Cancers (Basel). 2022;14(10).

37. Pouyan A, Ghorbanlo M, Eslami M, Jahanshahi M, Ziaei E, Salami A, et al. Glioblastoma multiforme: insights into pathogenesis, key signaling pathways, and therapeutic strategies. Mol Cancer. 2025;24(1):58.

38. Agosti E, Antonietti S, Ius T, Fontanella MM, Zeppieri M, Panciani PP. Glioma Stem Cells as Promoter of Glioma Progression: A Systematic Review of Molecular Pathways and Targeted Therapies. Int J Mol Sci. 2024;25(14).

39. Pommier Y, Nussenzweig A, Takeda S, Austin C. Human topoisomerases and their roles in genome stability and organization. Nat Rev Mol Cell Biol. 2022;23(6):407–27.

40. Senbabaoglu F, Aksu AC, Cingoz A, Seker-Polat F, Borklu-Yucel E, Solaroglu I, et al. Drug Repositioning Screen on a New Primary Cell Line Identifies Potent Therapeutics for Glioblastoma. Front Neurosci. 2020;14:578316.

41. Jungwirth G, Paul A, Wollner A, Warta R, Cao J, Fermi V, et al. Automated and personalized glioblastoma tumor organoid drug screening platform exposes sensitivity to proteasome and HDAC inhibitors. NPJ Precis Oncol. 2026;10(1).

42. Fisher B, Won M, Macdonald D, Johnson DW, Roa W. Phase II study of topotecan plus cranial radiation for glioblastoma multiforme: results of Radiation Therapy Oncology Group 9513. Int J Radiat Oncol Biol Phys. 2002;53(4):980–6.

43. Ozer BH, Cohen AL, Colman H, Penas-Prado M, de Groot J, Loghin ME, et al. Combination of metronomic oral pazopanib and topotecan for recurrent glioblastoma with and without previous bevacizumab: Results from a phase 2 clinical trial. Neurooncol Adv. 2026;8(1):vdaf261.

44. Spinazzi EF, Argenziano MG, Upadhyayula PS, Banu MA, Neira JA, Higgins DMO, et al. Chronic convection-enhanced delivery of topotecan for patients with recurrent glioblastoma: a first-in-patient, single-centre, single-arm, phase 1b trial. Lancet Oncol. 2022;23(11):1409–18.

45. Chandak P, Huang K, Zitnik M. Building a knowledge graph to enable precision medicine. Sci Data. 2023;10(1):67.

46. Cheng F, Kovacs IA, Barabasi AL. Network-based prediction of drug combinations. Nat Commun. 2019;10(1):1197.

47. Xiao Y, Chen X, Su H, Yang Q, Wang M, Li X. Signaling pathways and targeted therapy in hepatocellular carcinoma. Exp Hematol Oncol. 2026;15(1).

48. Liu X, Chen Z, Wang X, Yan P, Zong D, Guo W, et al. Current evidence and challenges of multitarget anti-angiogenic agents for glioblastoma: Results from clinical trials. iScience. 2025;28(10):113521.

49. Siegelin MD, Raskett CM, Gilbert CA, Ross AH, Altieri DC. Sorafenib exerts anti-glioma activity in vitro and in vivo. Neurosci Lett. 2010;478(3):165–70.

50. Schiff D, Jaeckle KA, Anderson SK, Galanis E, Giannini C, Buckner JC, et al. Phase 1/2 trial of temsirolimus and sorafenib in the treatment of patients with recurrent glioblastoma: North Central Cancer Treatment Group Study/Alliance N0572. Cancer. 2018;124(7):1455–63.

51. Hainsworth JD, Ervin T, Friedman E, Priego V, Murphy PB, Clark BL, et al. Concurrent radiotherapy and temozolomide followed by temozolomide and sorafenib in the first-line treatment of patients with glioblastoma multiforme. Cancer. 2010;116(15):3663–9.

52. Lee EQ, Kuhn J, Lamborn KR, Abrey L, DeAngelis LM, Lieberman F, et al. Phase I/II study of sorafenib in combination with temsirolimus for recurrent glioblastoma or gliosarcoma: North American Brain Tumor Consortium study 05-02. Neuro Oncol. 2012;14(12):1511–8.

53. Elmaci I, Altinoz MA. Targeting the cellular schizophrenia. Likely employment of the antipsychotic agent pimozide in treatment of refractory cancers and glioblastoma. Crit Rev Oncol Hematol. 2018;128:96–109.

54. Mahe C, Bernhard M, Bobirnac I, Keser C, Loetscher E, Feuerbach D, et al. Functional expression of the serotonin 5-HT7 receptor in human glioblastoma cell lines. Br J Pharmacol. 2004;143(3):404–10.

55. Kast RE. Glioblastoma chemotherapy adjunct via potent serotonin receptor-7 inhibition using currently marketed high-affinity antipsychotic medicines. Br J Pharmacol. 2010;161(3):481–7.

56. Bertrand M, Szeremeta F, Hervouet-Coste N, Sarou-Kanian V, Landon C, Morisset-Lopez S, et al. An adult Drosophila glioma model to highlight metabolic dysfunctions and evaluate the role of the serotonin 5-HT(7) receptor as a potential therapeutic target. FASEB J. 2023;37(11):e23230.

57. Meyer N, Henkel L, Linder B, Zielke S, Tascher G, Trautmann S, et al. Autophagy activation, lipotoxicity and lysosomal membrane permeabilization synergize to promote pimozide-and loperamide-induced glioma cell death. Autophagy. 2021;17(11):3424–43.

58. Zhong Y, Geng F, Mazik L, Yin X, Becker AP, Mohammed S, et al. Combinatorial targeting of glutamine metabolism and lysosomal-based lipid metabolism effectively suppresses glioblastoma. Cell Rep Med. 2024;5(9):101706.

59. Rintala TJ, Federico A, Latonen L, Greco D, Fortino V. A systematic comparison of data- and knowledge-driven approaches to disease subtype discovery. Brief Bioinform. 2021;22(6).

60. Consortium APG. AACR Project GENIE: Powering Precision Medicine through an International Consortium. Cancer Discov. 2017;7(8):818–31.

61. Alanis-Lobato G, Andrade-Navarro MA, Schaefer MH. HIPPIE v2.0: enhancing meaningfulness and reliability of protein-protein interaction networks. Nucleic Acids Res. 2017;45(D1):D408–D14.

62. McInnes L, Healy, J., & Melville, J. UMAP: Uniform Manifold Approximation and Projection for Dimension Reduction. arXiv; 2020.

63. van der Maaten L, & Hinton, G. Visualizing Data using t-SNE. Journal of Machine Learning Research. 2008;9:2579–605.

64. McInnes L, Healy, J., & Astels, S. hdbscan: Hierarchical density based clustering. Journal of Open Source Software. 2017;2(11):205.

65. Campello RJGB, Moulavi, D., & Sander, J. Density-Based Clustering Based on Hierarchical Density Estimates. Advances in Knowledge Discovery and Data Mining: Springer; 2013.

66. Frey BJ, Dueck D. Clustering by passing messages between data points. Science. 2007;315(5814):972–6.

67. Menche J, Sharma A, Kitsak M, Ghiassian SD, Vidal M, Loscalzo J, et al. Disease networks. Uncovering disease-disease relationships through the incomplete interactome. Science. 2015;347(6224):1257601.

68. Liberzon A, Birger C, Thorvaldsdottir H, Ghandi M, Mesirov JP, Tamayo P. The Molecular Signatures Database (MSigDB) hallmark gene set collection. Cell Syst. 2015;1(6):417–25.

69. Kanehisa M, Furumichi M, Sato Y, Kawashima M, Ishiguro-Watanabe M. KEGG for taxonomy-based analysis of pathways and genomes. Nucleic Acids Res. 2023;51(D1):D587–D92.

70. Chen EY, Tan CM, Kou Y, Duan Q, Wang Z, Meirelles GV, et al. Enrichr: interactive and collaborative HTML5 gene list enrichment analysis tool. BMC Bioinformatics. 2013;14:128.

71. Mundi PS, Dela Cruz FS, Grunn A, Diolaiti D, Mauguen A, Rainey AR, et al. A Transcriptome-Based Precision Oncology Platform for Patient-Therapy Alignment in a Diverse Set of Treatment-Resistant Malignancies. Cancer Discov. 2023;13(6):1386–407.

72. WHO Collaborating Centre for Drug Statistics Methodology, ATC classification index with DDDs, 2026. Oslo, Norway 2026.

73. Buniello A, Suveges D, Cruz-Castillo C, Llinares MB, Cornu H, Lopez I, et al. Open Targets Platform: facilitating therapeutic hypotheses building in drug discovery. Nucleic Acids Res. 2025;53(D1):D1467–D75.

74. Meng F, Xi Y, Huang J, Ayers PW. A curated diverse molecular database of blood-brain barrier permeability with chemical descriptors. Sci Data. 2021;8(1):289.

75. Guney E, Menche J, Vidal M, Barabasi AL. Network-based in silico drug efficacy screening. Nat Commun. 2016;7:10331.

76. Shannon P, Markiel A, Ozier O, Baliga NS, Wang JT, Ramage D, et al. Cytoscape: a software environment for integrated models of biomolecular interaction networks. Genome Res. 2003;13(11):2498–504.

77. Hristov BH, Singh M. Network-Based Coverage of Mutational Profiles Reveals Cancer Genes. Cell Syst. 2017;5(3):221–9 e4.

78. Cerami E, Gao J, Dogrusoz U, Gross BE, Sumer SO, Aksoy BA, et al. The cBio cancer genomics portal: an open platform for exploring multidimensional cancer genomics data. Cancer Discov. 2012;2(5):401–4.

79. Gao J, Aksoy BA, Dogrusoz U, Dresdner G, Gross B, Sumer SO, et al. Integrative analysis of complex cancer genomics and clinical profiles using the cBioPortal. Sci Signal. 2013;6(269):pl1.

80. de Bruijn I, Kundra R, Mastrogiacomo B, Tran TN, Sikina L, Mazor T, et al. Analysis and Visualization of Longitudinal Genomic and Clinical Data from the AACR Project GENIE Biopharma Collaborative in cBioPortal. Cancer Res. 2023;83(23):3861–7.

