## Supplementary for "Graph-Level Embedding of Tumor-Specific Networks Groups Mutationally Diverse Tumors"

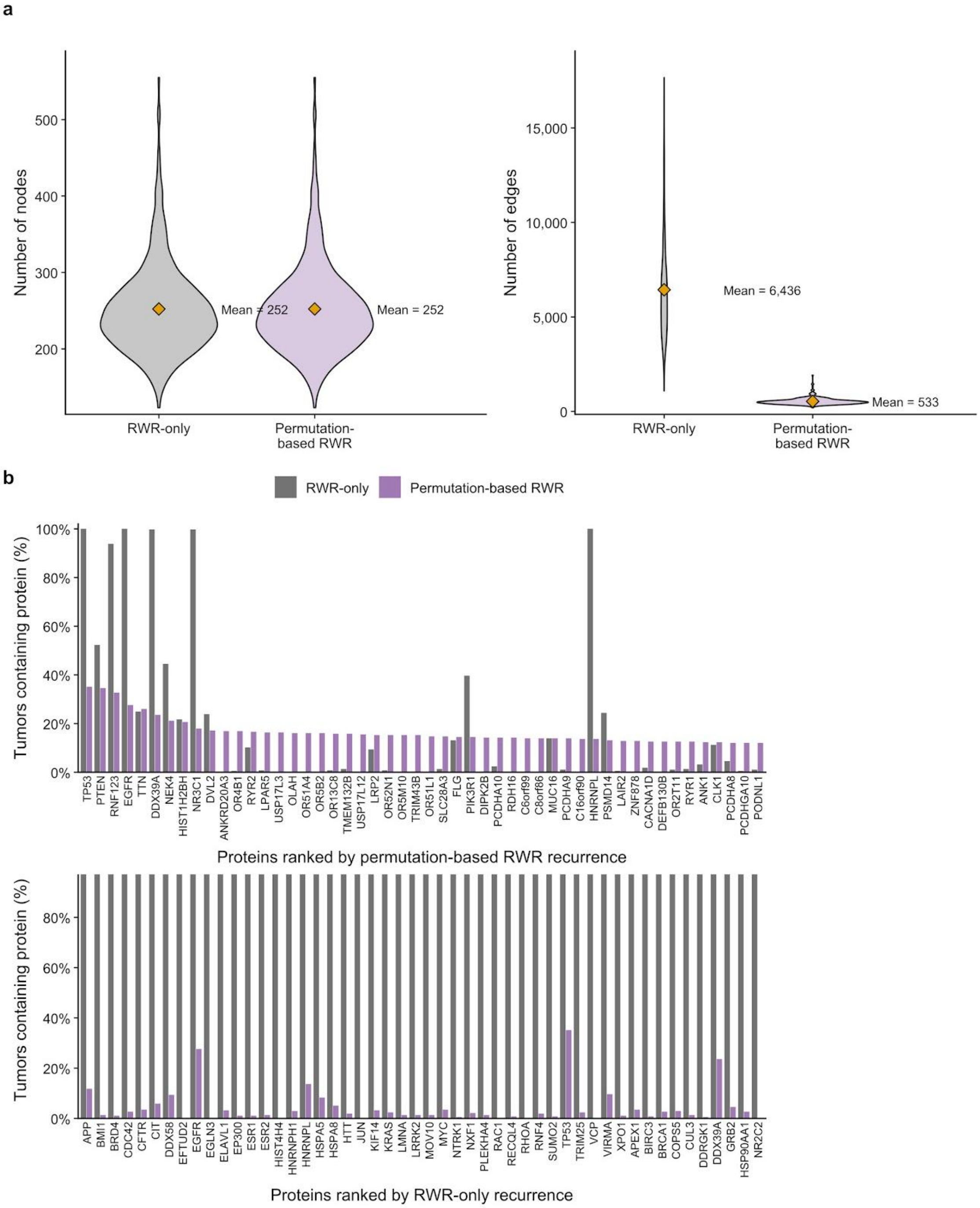


**Supplementary Figure 1.** (a) node and edge count distributions across RWR-only and permutation-based RWR scenarios. Since the number of nodes in the RWR-only approach is restricted to the number of nodes in the permutation-based approach, the means are exactly the same. (b) The top 50 nodes are plotted per each scenario.

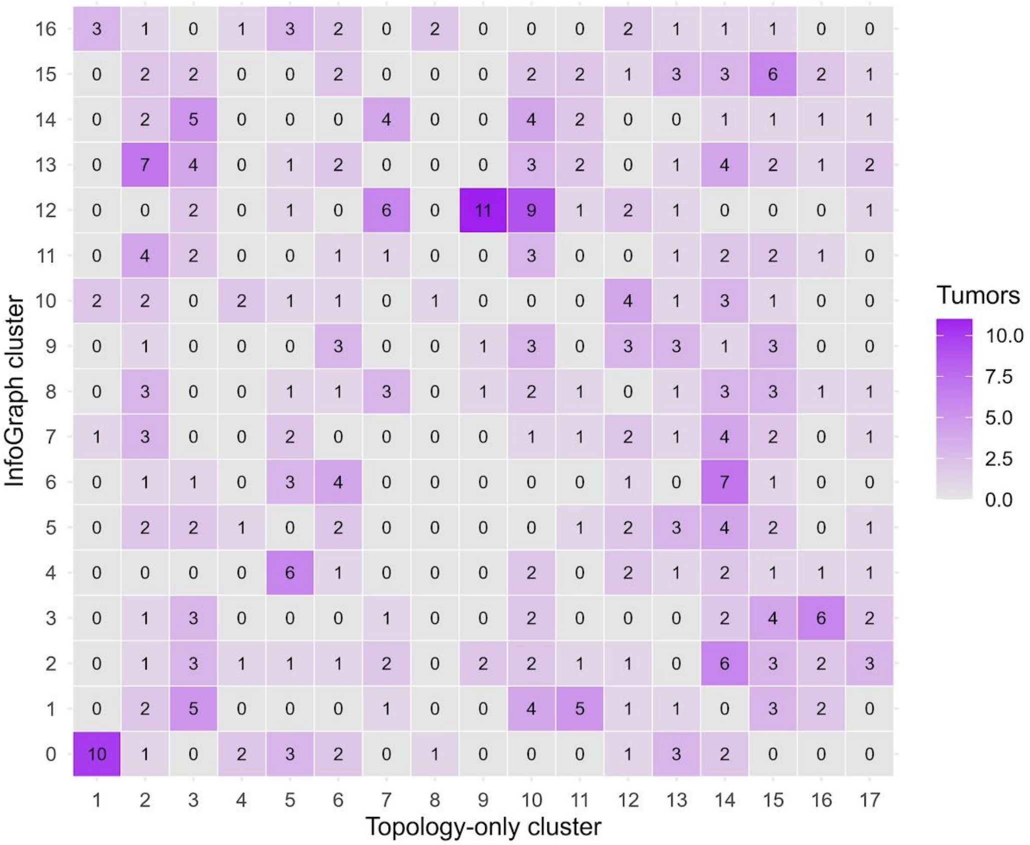


**Supplementary Figure 2.** Topology-only metrics driven clusters (formed by k-means) versus InfoGraph derived embeddings followed by our pipeline clusters showed agreement of ARI 0.04. The predefined cluster count in k-means is defined by 17 which is equal to the number of clusters in the Pareto optimum solution.

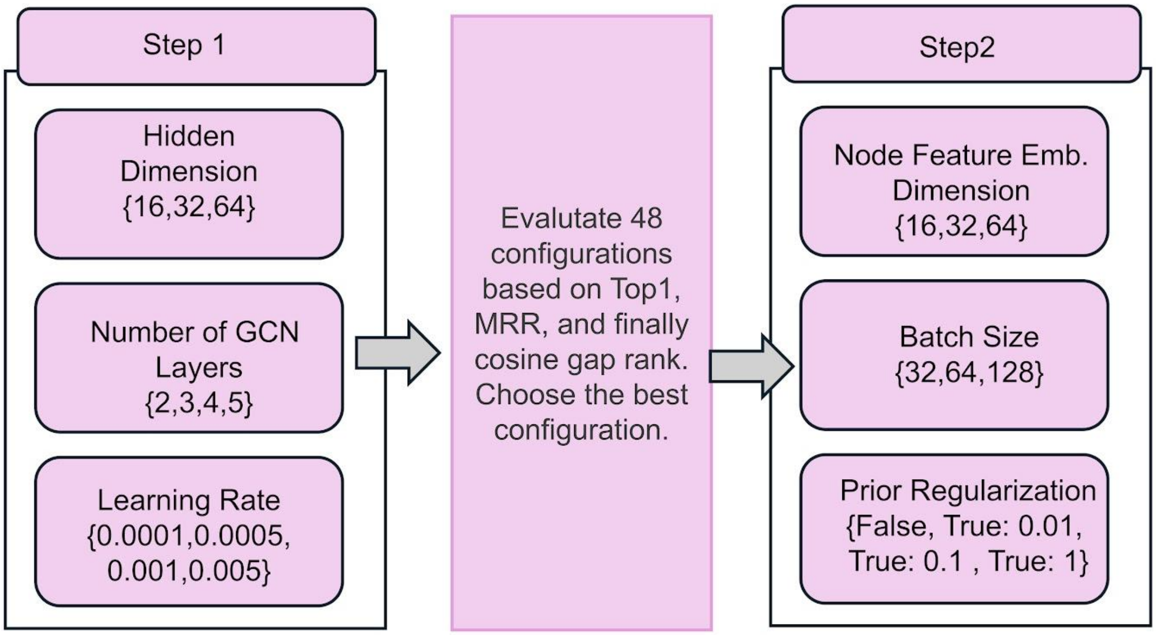


**Supplementary Figure 3.** Hyperparameters were tuned in two steps: first, hidden dimensions, number of layers, and learning rates. Then the best scoring configuration based on top1, MRR, and cosine gap rank was chosen to be kept, then we tuned the second step metrics: embedding dimensionality, batch size, and prior regularization settings.

**Supplementary Table 1. Hyperparameter search space for dimensionality reduction and clustering algorithms**

| Algorithm | Parameter | Values | Status |
| --- | --- | --- | --- |
| tsne | n_components | 2 | Fixed |
| tsne | perplexity | 2, 5, 15, 40, 60 | Tuned |
| tsne | early_exaggeration | 6, 12, 20, 30 | Tuned |
| tsne | learning_rate | auto | Fixed |
| tsne | max_iter | 5000 | Fixed |
| tsne | n_iter_without_progress | 50 | Fixed |
| tsne | random_state | 123 | Fixed |
| tsne | method | exact | Fixed |
| tsne | init | pca, random | Tuned |
| umap | n_neighbors | 5, 30, 50, 100, 200, 300 | Tuned |

| | | | |
| --- | --- | --- | --- |
| umap | init | pca, tswspectral | Tuned |
| umap | min_dist | 0.1, 0.2, 0.4, 0.6, 0.9 | Tuned |
| umap | local_connectivity | 1, 5, 10, 15, 30 | Tuned |
| umap | random_state | 123 | Fixed |
| umap | n_components | 2 | Fixed |
| affinity_propagation | damping | 0.5, 0.6, 0.7, 0.8, 0.9 | Tuned |
| affinity_propagation | max_iter | 10000 | Fixed |
| affinity_propagation | convergence_iter | 60 | Fixed |
| affinity_propagation | random_state | 42 | Fixed |
| hdbscan | min_cluster_size | 2, 9, 16, 23, 30 | Tuned |
| hdbscan | min_samples | 2, 10, 18, 26, 34, 42 | Tuned |
| hdbscan | alpha | 0.2, 1.2, 2.2, 3.2, 4.2, 5.2, 6.2, 7.2, 8.2, 9.2 | Tuned |
| hdbscan | cluster_selection_epsilon | 0, 6, 12, 18, 24 | Tuned |
| hdbscan | prediction_data | True | Fixed |

**Supplementary Table 2. Packages and versions used in the study.**

| | |
| --- | --- |
| **RWR** | |
| python | 3.10.18 |
| igraph | 0.11.3 |
| networkx | 2.8.4 |
| numpy | 1.23.5 |
| pandas | 1.5.3 |
| matplotlib | 3.7.0 |
| **InfoGraph** | |
| python | 3.8.20 |
| networkx | 3.1 |
| pytorch | 1.6.0 |

| | |
| --- | --- |
| torch-geometric | 1.6.1 |
| torch-scatter | 2.0.5 |
| torch-sparse | 0.6.7 |
| torch-cluster | 1.5.7 |
| torch-spline-conv | 1.2.0 |
| cudatoolkit | 10.2.89 |
| scikit-learn | 1.3.2 |
| numpy | 1.24.4 |
| scipy | 1.10.1 |
| pandas | 2.0.3 |
| **Clustering** | |
| python | 3.11.11 |
| networkx | 3.6.1 |
| umap-learn | 0.5.12 |
| hdbscan | 0.8.39 |
| scikit-learn | 1.7.2 |
| numpy | 1.26.4 |
| scipy | 1.15.3 |
| pandas | 2.3.3 |
| pynndescent | 0.5.13 |
| statsmodels | 0.14.6 |
| matplotlib | 3.10.7 |
| **Network proximity** | |
| python | 2.7.18 |
| networkx | 2.2 |
| numpy | 1.16.6 |
| scipy | 1.2.1 |
| pandas | 0.24.2 |
